# PEGylated Extracellular Vesicle–Liposome Hybrids for siRNA Delivery and Enhanced Cellular Uptake in Schwann Cells

**DOI:** 10.64898/2026.12.18.775100

**Authors:** Zied Ferjaoui, MA Xuanchao, Tatiana El Jalkh, Damien Le Menuet, Yun Luo, Halima Alem, Hugo Salmon, Sophie Bernard

## Abstract

Schwann cells play a central role in peripheral nerve maintenance and regeneration, partly through the secretion of extracellular vesicles (EVs) that mediate intercellular communication and transport bioactive molecules, including proteins and RNAs. Schwann cell-derived EVs have been shown to promote axonal regeneration, although their biological effects may be either neuroprotective or pathological depending on their molecular cargo and cellular context. These properties make Schwann cell-derived EVs promising candidates for the development of hybrid nanocarriers for nucleic acid delivery. In this study, we introduce a magnetic EVs-liposome hybrid for the delivery of a labeled small interfering RNA (siRNA) to Schwann cells. EVs loaded with superparamagnetic iron oxide nanoparticles (SPIONs) were generated from MSC-80 Schwann cells, while DPPC/cholesterol/DSPE-PEG2000 liposomes were prepared and loaded with a labeled siRNA. The two nanovesicle populations were combined by repeated freeze-thaw cycles. FRET and flow cytometry analyses supported enhanced lipid mixing and association between PEGylated liposomes and SPION-loaded EVs. The resulting hybrids exhibited a mean hydrodynamic diameter of approximately 158 nm, a negative surface potential, and magnetic properties associated with the incorporated SPIONs. The hybrids remained relatively stable under the tested storage and serum-containing conditions. Cellular experiments showed increased cell-associated fluorescence compared with PEGylated liposomes, while Raman analysis confirmed the presence of iron oxide-associated signals in treated Schwann cells. No detectable increase in cytotoxicity or early apoptosis was observed. Exposure to 41°C induced an Hsp70 response independently of hybrid nanovesicle treatment. Overall, these results establish a proof of concept for magnetic EVs-liposome hybrids as a platform for model siRNA delivery to Schwann cells.

**Graphical Abstract:** Extracellular vesicles derived from Schwann cells and loaded with superparamagnetic iron oxide nanoparticles were hybridized with siRNA-loaded PEGylated liposomes through repeated freeze-thaw cycles to generate magnetic extracellular vesicle-liposome hybrids. The resulting hybrids combine extracellular-vesicle membrane properties, magnetic functionality, and model siRNA loading, and show enhanced cell-associated fluorescence in Schwann cells, providing a versatile platform for siRNA transport and delivery.

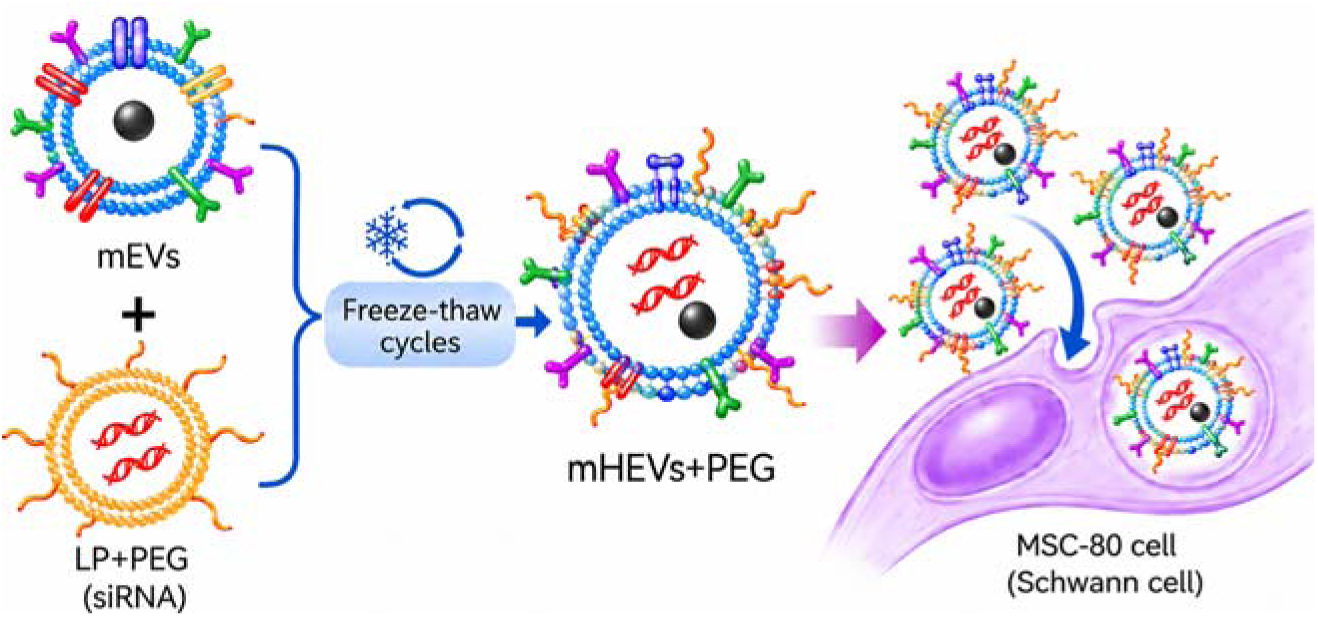

## 1 INTRODUCTION

Myelin is a specialized multilamellar membrane structure that surrounds axons and facilitates the rapid and efficient propagation of electrical signals along the nervous system^1,2^. In the peripheral nervous system (PNS), myelin is produced by Schwann cells, hyperlipidic cells with a large surface of exchange which are known to promote axonal regeneration in particular via their extracellular vesicles^3^. It also participate in axonal support, nerve repair, and regeneration following peripheral nerve injury^4–6^. Alterations in the Schwann-cell functions or myelin organization can therefore lead to substantial neurological dysfunction^6–8^.

Charcot–Marie–Tooth (CMT) disease comprises a heterogeneous group of inherited peripheral neuropathies characterized by progressive abnormalities of peripheral nerves^9^. CMT1A is the most common demyelinating form and is generally associated with duplication of the *PMP22* gene, resulting in increased PMP22 expression and abnormalities in myelin homeostasis ^10–13^. PMP22 is an integral membrane protein expressed by Schwann cells and contributes to the organization and maintenance of peripheral myelin^14–16^. Increased PMP22 expression can disturb Schwann-cell homeostasis and has been associated with protein misfolding, aggregation, and cellular stress ^17–19^.

Several molecular approaches have consequently been investigated to modulate PMP22 expression or to interfere with the cellular consequences associated with PMP22 dysregulation^20–23^. RNA interference represents one possible strategy for reducing the expression of a selected gene, and previous studies have investigated siRNA-based approaches targeting PMP22 expression^20,24–26^. However, efficient delivery of nucleic acids to target cells remains a major challenge because siRNAs are highly hydrophilic, susceptible to degradation, and poorly able to cross cellular membranes without an appropriate delivery system^27–31^.

Nanoparticle-based delivery systems have therefore attracted considerable interest for the transport of nucleic acids^32,33^. Liposomes are among the most extensively investigated nanocarriers because their lipid bilayer can accommodate hydrophilic and hydrophobic molecules and their composition can be adjusted to modify stability, surface properties, and cellular interactions^28–31,34^. In addition, lipid nanoparticles and liposomal systems have been widely explored for nucleic-acid delivery because of their capacity to protect cargo from the extracellular environment and facilitate cellular uptake^30,31,34^.

Extracellular vesicles, including exosomes, constitute another class of naturally occurring nanoscale carriers^35,36^. These vesicles are released by cells and contain proteins, lipids, and nucleic acids involved in intercellular communication^37^. Their endogenous origin and biological membrane composition have stimulated considerable interest in their use as potential nanocarriers for the transport of therapeutic or experimental cargoes^38–40^. In particular, extracellular vesicles may interact with recipient cells through membrane and receptor-mediated mechanisms, providing opportunities for the delivery of associated biomolecules^41–44^.

Nevertheless, the use of extracellular vesicles as delivery systems also presents challenges, including limited loading capacity, heterogeneity, production yield, and difficulties associated with controlled cargo incorporation^45–49^. Combining extracellular vesicles with synthetic liposomes has therefore emerged as an approach for generating hybrid nanostructures that may combine selected properties of both systems^40–43^. Liposome-exosome hybridization can be achieved using several approaches, including freeze-thaw cycles, extrusion, sonication, or other membrane-fusion procedures^41,46^. Such hybrid systems have been investigated for improving membrane interactions, cargo loading, and delivery properties^43,49^.

In addition to their biological and physicochemical properties, nanocarriers can be endowed with magnetic functionality through the incorporation of superparamagnetic iron oxide nanoparticles (SPIONs). Iron oxide nanoparticles have been widely investigated in biomedical applications because of their magnetic properties and their ability to respond to an externally applied magnetic field^50,51^. Magnetic nanoparticles have also been incorporated into nanocarriers to enable magnetic manipulation, imaging, or other externally controlled functions^52,53^.

The combination of magnetic nanoparticles with extracellular vesicles and liposomes may therefore provide a multifunctional nanoplatform^54,55^. Importantly, such a platform can be investigated independently of a specific therapeutic application, first establishing its physicochemical properties, stability, interaction with cells, and capacity to associate with a model nucleic acid^56,57^.

In the present study, we developed magnetic extracellular vesicles–liposome hybrids merging SPION-loaded extracellular vesicles derived from MSC-80 Schwann cells and siRNA-loaded PEGylated liposomes (see scheme 1) to deliver gene therapies. A labeled siRNA was used specifically as a tracer to evaluate the feasibility of siRNA incorporation and cellular delivery; it was not used to investigate gene silencing or to provide a therapeutic effect. The liposomal component was composed of DPPC, cholesterol, and DSPE-PEG2000, while the EVs component contained incorporated Fe_3−δ_O_4_ nanoparticles. Hybridization was performed by repeated freeze–thaw cycles. The resulting nanovesicles were characterized in terms of membrane mixing, morphology, size, surface charge, magnetic properties, storage stability, and behavior in serum-containing media. Their interaction with MSC-80 Schwann cells was subsequently investigated by fluorescence microscopy and Raman spectroscopy. Finally, the cellular response to elevated temperature was evaluated through Hsp70 expression.

**Scheme 1.**
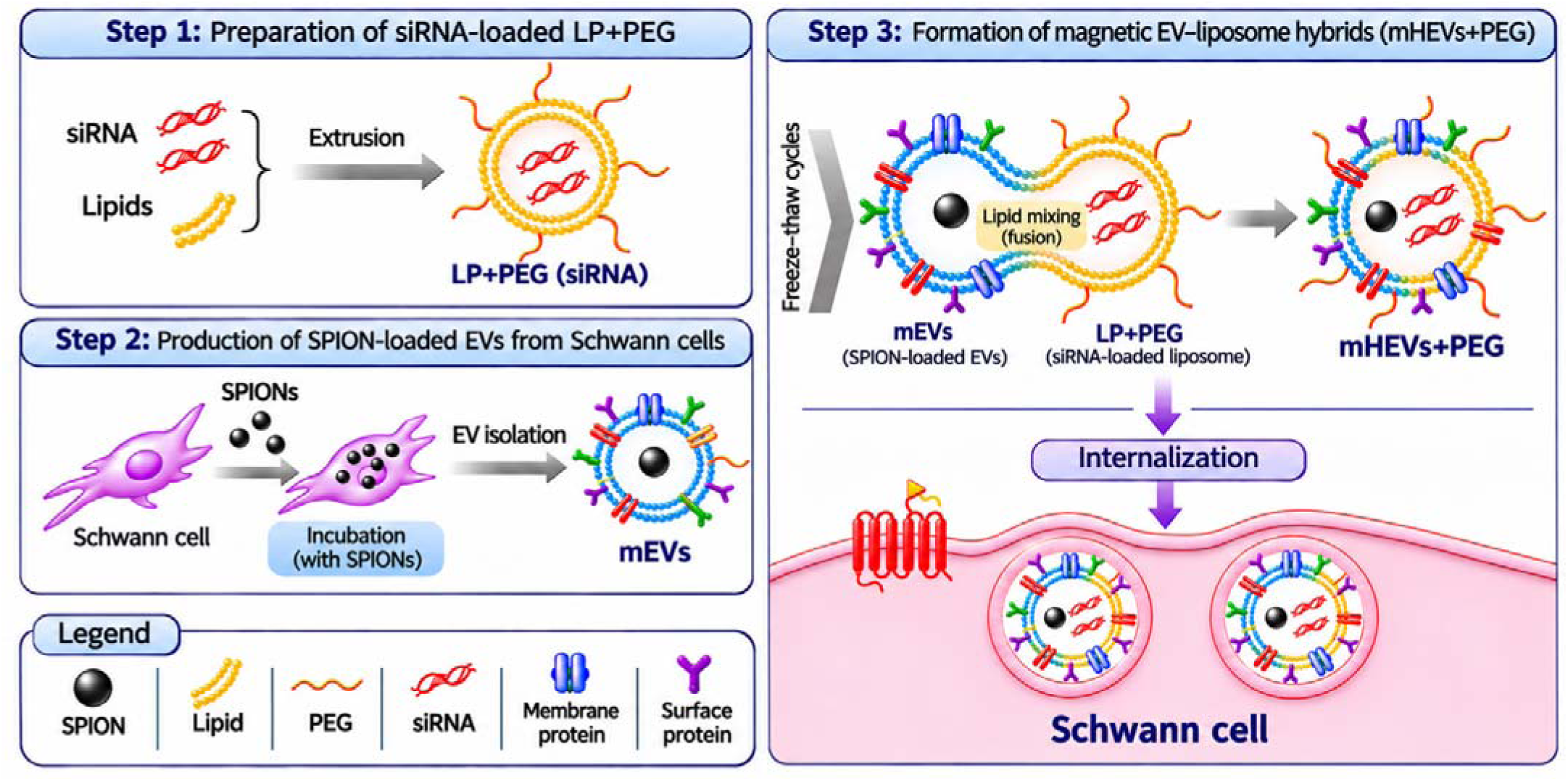
mHEVs+PEG with targeting ability used for gene therapy in PNS.

## 2 MATERIALS AND METHODS

### 2.1 Materials

1,2-Dipalmitoyl-sn-glycero-3-phosphocholine (DPPC), MISS SIRNA FLUOR UNIV NEG CNTRL #1 CYANI (siRNA), Dulbecco’s Modified Eagle Medium (DMEM) high glucose, phosphate-buffered saline (PBS), fetal bovine serum (FBS), 100 U.mL^-1^ penicillin/streptomycin, GlutaMAX supplement, iron(III) chloride hexahydrate (98%), iron(II) sulfate heptahydrate (99.5%), ammonia solution (NH□, 28–30% w/v), and sodium citrate (99.8%) were obtained from Sigma-Aldrich (St. Louis, MO, USA). Cholesterol (Chol), 1,2-distearoyl-sn-glycero-3-phosphoethanolamine-N-[amino(polyethylene glycol)-2000] (DSPE-PEG2000), 1-oleoyl-2-{6-[(7-nitro-2-1,3-benzoxadiazol-4-yl)amino]hexanoyl}-sn-glycero-3-phosphate (NBD-PA), and 1,2-dioleoyl-sn-glycero-3-phosphoethanolamine-N-(lissamine rhodamine B sulfonyl) (Rhod-PE) were purchased from Avanti Polar Lipids (Alabaster, AL, USA). Exosome-depleted fetal bovine serum (50 mL, A2720803), dimethyl sulfoxide (DMSO, 99%), and secondary antibodies for Western blotting, including goat anti-mouse IgG (H+L) DyLight™ 800 (SA5-35521) and goat anti-rabbit IgG (H+L) DyLight™ 680 (35568), were obtained from Thermo Fisher Scientific (Waltham, MA, USA). Mouse monoclonal anti-Hsp70 antibody (ab2787) and rabbit polyclonal anti-β-actin antibody (ab8227) were purchased from Abcam (Cambridge, UK).

### 2.2 Synthesis of Fe_3−δ_O_4_ nanoparticles

Magnetic iron oxide nanoparticles were synthesized by a coprecipitation procedure^58,59^. Briefly, FeCl_3_·6H_2_O (6 mmol, 1.62 g) and FeSO_4_·7H_2_O (5 mmol, 1.39 g) were dissolved in 40 mL of deionized water. The resulting solution was heated to 90°C under an argon atmosphere. Ammonium hydroxide (5 mL, 28%) was then added, followed by the dropwise addition of sodium citrate (4.40 g, 14.9 mmol) dissolved in 15 mL of water. The mixture was stirred for 30 min, resulting in the formation of a black precipitate. The nanoparticles were collected using magnetic separation, washed several times with ethanol, and finally redispersed in 100 mL of water. The resulting iron oxide nanoparticles are referred to as Fe_3−δ_O_4_ or SPIONs throughout the manuscript.

### 2.3 Preparation of siRNA-loaded liposomes

Liposomes were prepared using DPPC, cholesterol, and DSPE-PEG2000 at a molar ratio of 85:10:5. For fluorescence-based experiments, NBD-PA and Rhod-PE were incorporated into the lipid formulation at the indicated concentrations.

The lipids were dissolved in 1 mL of chloroform and dried under an argon atmosphere for 2 h to form a lipid film. The film was subsequently hydrated with 1 mL of PBS containing 4 nmol of labeled siRNA. The resulting suspension was extruded ten times through a 100-nm polycarbonate membrane at 60°C^60^. Non-encapsulated siRNA was removed by centrifugation^61^. The resulting siRNA-loaded PEGylated liposomes were stored in PBS at 4°C until use.

Non-PEGylated liposomes were prepared using DPPC and cholesterol at a molar ratio of 90:10 and were used as a comparative formulation in fusion experiments.

### 2.4 Cell culture and bioproduction of SPION-loaded extracellular vesicles

MSC-80 cells, a mouse Schwann cell-derived cell line, were cultured at 37 °C in a humidified atmosphere containing 5% CO□ in DMEM supplemented with 10% FBS, 1× penicillin/streptomycin, and 1× GlutaMAX. For extracellular-vesicle production, exosome-depleted FBS was used to minimize contamination by bovine extracellular vesicles (see scheme 2). MSC-80 cells were cultured under these conditions before exposure to Fe_3−δ_O_4_ nanoparticles^62^. For SPION loading, approximately 1 × 10^7^ cells were initially cultured in exosome-depleted medium for 24 h and subsequently incubated with 100 µg.mL^-1^ Fe_3−δ_O_4_ nanoparticles for an additional 24 h. Cells were washed with PBS to remove extracellular nanoparticles and maintained for a further 48 h at 37°C to allow extracellular-vesicle production. The culture supernatant obtained from a 175 cm^2^ flask was sequentially centrifuged at 300 × g for 10 min, 1500 × g for 15 min, and 12,000 × g for 30 min at 4°C. The resulting supernatant was filtered through a 0.22-µm membrane and subjected to ultracentrifugation at 150,000 × g for 2 h at 4°C^63,64^. The pellet was washed with PBS and resuspended in 1 mL of PBS. The resulting SPION-containing extracellular vesicles are referred to as mVEs.

**Scheme 2.**
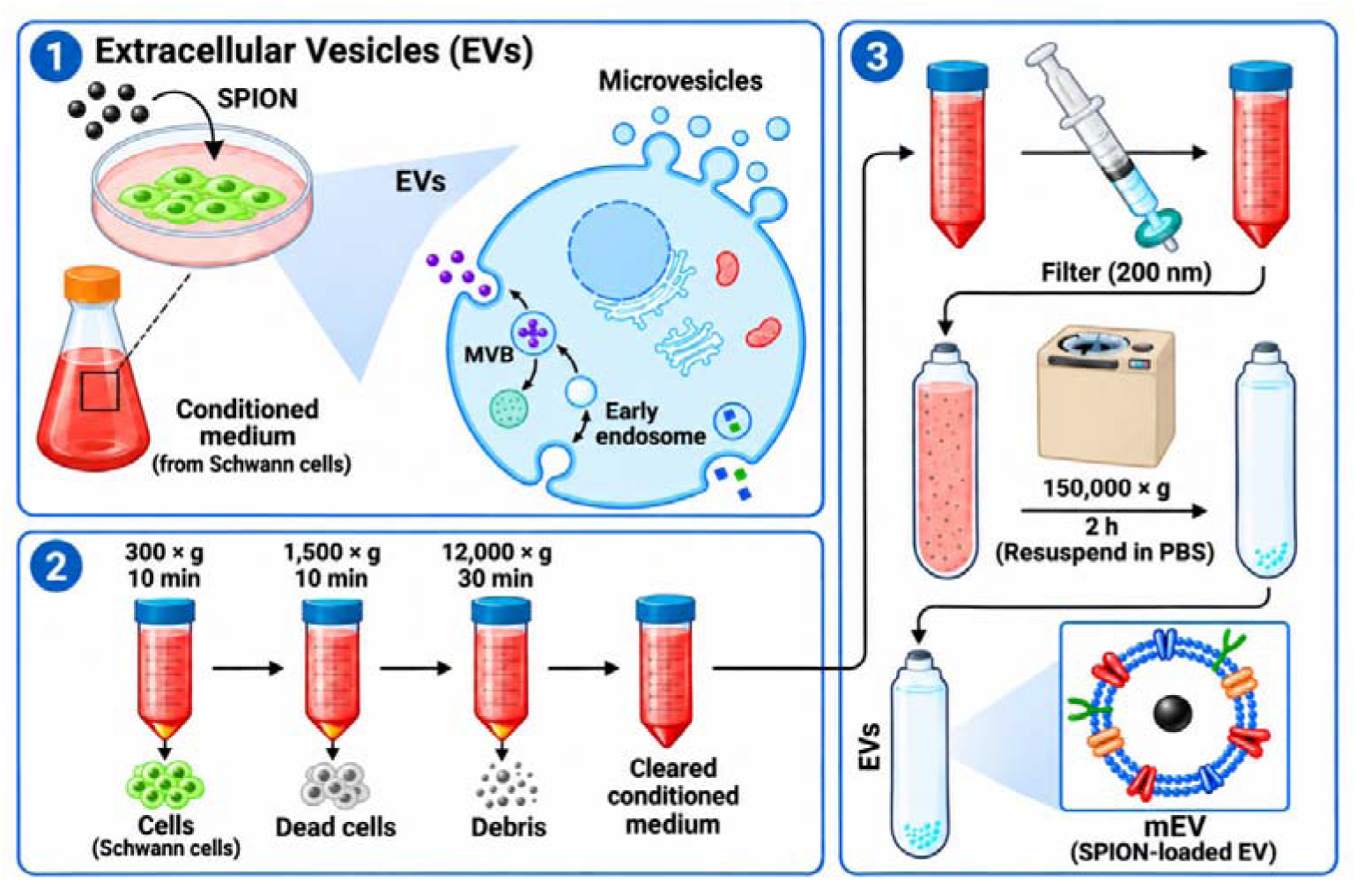
Schematic diagram of the ultracentrifugation-based extracellular vesicles isolation: (1) MSC-80 cells were incubated with iron oxide, (2) centrifuged at different speeds and (3) undergone filtration and ultracentrifugation.

### 2.5 Formation of extracellular vesicles-liposome hybrids

SPION-loaded exosomes and siRNA-loaded liposomes were mixed at an equal volume ratio in PBS. The mixture was subjected to ten freeze–thaw cycles to promote interactions between the extracellular vesicle and liposomal membranes and formation of hybrids^65,66^. The resulting magnetic extracellular vesicle–liposome hybrids are referred to as mHExo+PEG when PEGylated liposomes were used.

The freeze–thaw procedure was considered a membrane-mixing/fusion approach rather than a direct demonstration of complete fusion of every vesicle. Fusion was therefore evaluated using complementary FRET and flow-cytometry analyses.

### 2.6 Physicochemical characterization

Transmission electron microscopy (TEM) was performed using a JEM-ARM 200F microscope operated at 200 kV to investigate nanovesicle morphology.

Hydrodynamic diameter, polydispersity index (PDI), and zeta potential were measured by dynamic light scattering (DLS) using a Malvern Zetasizer at room temperature. Measurements were performed using a 633 nm He–Ne laser with a nominal power of 4 mW.

Nanoparticle tracking analysis (NTA) was performed using a NanoSight NS300 instrument. Measurements were obtained in triplicate.

Magnetic properties were investigated using vibrating sample magnetometry (VSM). Measurements were performed for Fe_3−δ_O_4_ nanoparticles, mExos, and mHExo+PEG.

### 2.7 Flow-cytometry analysis of EVs-LP association

For flow-cytometry experiments, liposomes were labelled with Rhod-PE, whereas extracellular vesicles were labelled using Annexin V-FITC. Approximately 10,000 events were acquired using a FACSCalibur flow cytometer. Excitation was performed at 561 nm for rhodamine and 488 nm for FITC.

Single-labelled samples were used to establish fluorescence gates, while non-fluorescent 1-µm microspheres and 0.5 µm multicolour beads were used as size references. Regions of interest were defined based on Annexin V-positive extracellular vesicle-associated events and Rhod-PE-positive liposomal events. Double-positive events were considered indicative of the coexistence of both fluorescent signals within detected particles or particle-associated structures.

Because flow cytometry cannot by itself distinguish complete membrane fusion from close membrane association or aggregation, these measurements were interpreted together with the FRET experiments.

### 2.8 FRET analysis of lipid mixing

Membrane mixing between liposomes and extracellular vesicles was investigated using a FRET-based assay. Liposomes contained 1% NBD-PA and 1% Rhod-PE. Samples of 200 µL containing equal numbers of particles were analyzed using a SpectraMax M5 microplate reader.

Samples were excited at 460 nm, and fluorescence was monitored at 534 nm for NBD and 583 nm for rhodamine. Dilution of the fluorescent lipids following lipid mixing with an unlabelled membrane decreases FRET and results in an increase in NBD fluorescence.

Changes in NBD fluorescence were therefore used as an indicator of lipid mixing. An increase in NBD fluorescence was interpreted as being compatible with enhanced membrane mixing and fusion between the liposomal and extracellular vesicle membranes, rather than as definitive evidence of complete fusion of individual vesicles.

### 2.9 Stability in serum-containing medium and assessment of surface changes

mHEVs+PEG samples were diluted in DMEM containing 0, 10, or 50% FBS and incubated at 37°C for 0, 2, 5, 24, 48, or 72 h. Following incubation, the magnetic hybrids were recovered by magnetic separation for 20 min and washed three times with PBS before redispersion.

Hydrodynamic diameter, PDI, and zeta potential were subsequently measured. These measurements were used to evaluate changes in colloidal properties after exposure to protein-containing media. Changes in size or surface charge were interpreted as indicators of possible interactions with serum components, without assuming the formation or absence of a specific protein corona.

### 2.10 Cell viability and metabolic activity

MSC-80 cells were seeded in 96-well plates at 1 × 10^4^ cells per well and incubated overnight. Cells were subsequently exposed to mEVs+PEG for 2, 5, 24, 48, or 72 h at 37°C. Additional experiments were performed using a 5 h incubation at 41°C followed by incubation at 37°C. Cell metabolic activity was assessed using the MTT assay^67^. Briefly, MTT solution was added to a final concentration of 5 mg.mL^-1^ and cells were incubated for 3 h^68^. DMSO (50 µL) was subsequently added to dissolve the resulting formazan crystals, and absorbance was measured at 540 nm^69^. Results were expressed relative to untreated control cells.

Because the MTT assay reflects cellular metabolic activity and does not directly distinguish proliferation from changes in metabolic state, increases in MTT signal were not interpreted as direct evidence of proliferation unless independently confirmed by a proliferation assay.

### 2.11 Apoptosis analysis

MSC-80 cells were seeded at 1 × 10^5^ cells per well in 2 mL of culture medium and incubated overnight. Cells were subsequently treated with mHEVs+PEG or left untreated as controls. Cells were incubated for 24 h at 37°C or exposed to 41°C for 5 h, as indicated.

Cells were collected and stained using Annexin V and propidium iodide according to the manufacturer’s protocol. Early apoptotic, late apoptotic/dead, and viable cell populations were quantified by flow cytometry.

### 2.12 Cellular internalization of hybrids

Cellular association of the nanovesicles was investigated using confocal microscopy. MSC-80 cells were exposed to fluorescent nanovesicles for the indicated incubation times. Cells were subsequently fixed with 4% paraformaldehyde, washed, and permeabilized using 0.25% Triton X-100 and 0.1% Tween 20. Nuclei were stained using bisbenzimide.

Confocal images were acquired using a Zeiss LSM880 Airyscan microscope. Fluorescence intensity was quantified from independent microscopic fields using the same acquisition parameters between experimental groups.

Because fluorescence associated with a cell does not by itself establish cytosolic release of siRNA, the results were interpreted as evidence of cellular association and/or uptake of fluorescent nanovesicle-associated material.

### 2.13 Raman analysis of SPION-containing hybrids in cells

For Raman experiments, MSC-80 cells were incubated with approximately 2.28 × 10^9^ magnetic hybrids for 24 h. Cells were subsequently fixed, washed with distilled water, and air dried.

Raman measurements were performed using an XploRA PLUS Raman microscope equipped with a 638-nm laser operated at 2 mW. A 10% filter, 600 grooves/mm grating, 100× air objective, 100-µm slit, and 300 µm confocal hole were used. Spectra were collected over the 200-3000 cm^−1^ range using a 1-s integration time and a spatial step of approximately 0.85 µm.

Raman signals characteristic of iron oxide were used to assess the presence of SPION-associated material within treated cells. Detection of iron oxide-associated Raman signals was interpreted as evidence of cellular association of SPION-containing material but not as definitive proof that intact hybrids remained structurally unchanged after cellular uptake.

### 2.14 Cellular Stress and Heat Shock Proteins

RNA extraction and RT-qPCR protocols were performed as previously described by Sanpathkumar et al.^70^.

#### Total RNA isolation

Briefly, total RNA was extracted from each sample using 500 μL of TRIzol reagent (Ambion Life Technologies, 15596018) on ice. RNA precipitation was performed in 100% ethanol in the presence of glycogen overnight at −20°C. The following day, RNA was pelleted by centrifugation and washed three times with 70% cold ethanol. After drying, RNA samples were resuspended in 20 μL of RNA resuspension buffer containing 0.1 mM EDTA, pH 8.0. RNA concentration was determined using a NanoDrop spectrophotometer, and samples were stored at −80°C until RT-qPCR analysis.

#### RT-qPCR

Reverse transcription of 250 ng of total RNA was performed using random primers (Promega, C1181) and MMLV reverse transcriptase (Sigma, M1302), according to the manufacturers’ instructions. Quantitative real-time PCR reactions were performed in 384-well plates in a final volume of 7 μL per well, containing 300 nM of each gene-specific primer, 3.5 ng of cDNA, and 1× SYBR Green Master Mix (Absolute qPCR Mix, SYBR Green, ROX, Thermo Fisher, AB1162B). All reactions were performed in triplicate. qPCR experiments were carried out using a Bio-Rad CFX384 system, including a no-template control (NTC) to monitor for primer-dimer formation and a no-reverse-transcriptase control (NRT) to detect potential genomic DNA contamination.

#### Reference genes and data analysis

*Tbp* and *Ppia* were identified as the most stable reference genes under the experimental conditions used in this study. The normalization factor was calculated from the mean Cq values of *Tbp* and *Ppia* for each sample. Relative gene expression was calculated using the 2−ΔΔCt method.[31] Data were analyzed using GraphPad Prism v8.0.

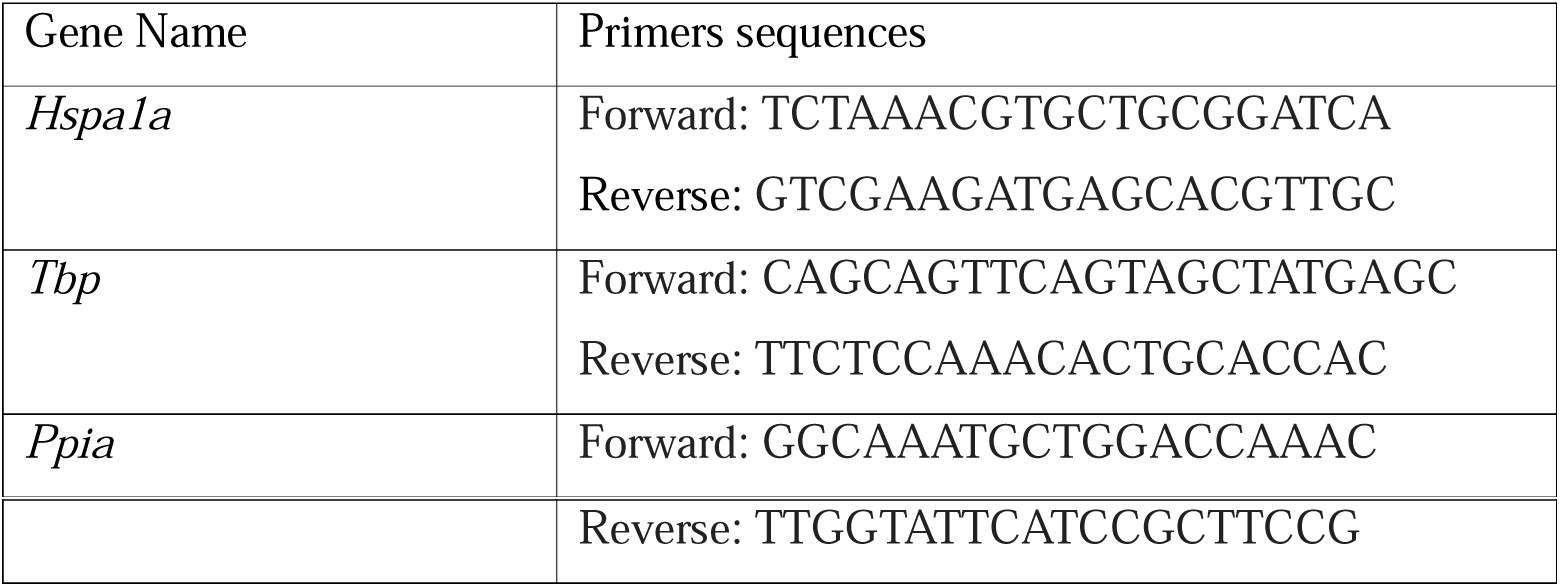

#### Western blot

MSC-80 cells (1 × 10^6^) were seeded in 6-well plates and cultured for 24 h in DMEM supplemented with GlutaMAX, 10% (v/v) FBS, 1× GlutaMAX, and 1× Antibiotic-Antimycotic. The culture medium was then replaced with 2 mL of fresh medium containing magnetic hybrid exosome–liposome nanovesicles (mHEVs+PEG) at a concentration corresponding to 100 μg·mL^-1^ of magnetic material and incubated for 5 h at 41°C. Cells were subsequently washed three times with PBS and harvested using a cell scraper in 100 μL of RIPA lysis buffer supplemented with protease inhibitors. Lysates were centrifuged at 12,000 × g for 20 min at 4°C. Equal amounts of protein (20 μg) were separated by 10% SDS-PAGE and transferred onto nitrocellulose membranes. Membranes were blocked with 5% BSA in TBST (TBS containing 0.1% Tween-20) at room temperature. Mouse monoclonal anti-Hsp70 antibody (5A5, Abcam) was used at a 1:1000 dilution, and rabbit polyclonal anti-β-actin antibody (ab8227, Abcam) at 1:5000. Goat anti-rabbit IgG DyLight 800 and goat anti-mouse IgG DyLight 680 secondary antibodies (Thermo Scientific) were used at 1:10,000. Membranes were scanned using an Odyssey infrared imaging system (LI-COR), and signal intensities were quantified using Odyssey Application Software version 3.0 (LI-COR).

#### Immunocytochemistry

Cells were rinsed twice with PBS and fixed with 4% paraformaldehyde for 5 min. After three washes with PBS, cells were permeabilized with 0.1% Triton X-100 in PBS for 20 min and subsequently washed with PBS. Cells were blocked for 1 h at room temperature using blocking buffer containing 2% BSA and 0.2% Tween-20. Cells were then incubated overnight at 4°C with anti-Hsp70 primary antibody (ab2787, Abcam; 1:200). The following day, cells were washed and incubated for 2 h at room temperature with donkey anti-mouse Cy3 secondary antibody (Jackson ImmunoResearch, 715-545-150; 1:500). Cells were subsequently washed and stained with Hoechst. Coverslips were mounted after three final PBS washes. Images were acquired using a Zeiss LSM880 Airyscan confocal microscope.

#### Statistical Data Analysis

Data are presented as the mean ± standard deviation (SD) (n ≥ 3). Statistical significance between two groups was assessed using Student’s t-test with GraphPad Prism software, version 3.0 (USA). A minimum confidence level of 95% was considered statistically significant (*** P< 0.0001; ** P< 0.01; * P < 0.05; NS, not statistically significant).

## 3 RESULTS AND DISCUSSION

### 3.1 Formation of magnetic hybrids

The overall strategy used to generate the magnetic extracellular vesicle-liposome hybrids is illustrated in Scheme 3. First, SPIONs were prepared using the aqueous co-precipitation procedure previously established and reported by our group^58,59,71^. The resulting iron oxide nanoparticles were extensively characterized in our previous studies, confirming their nanoscale size, morphology, colloidal properties, and magnetic behavior (**Figure S1** and **S2**)^58,59,71^. Briefly, MSC-80 Schwann cells were incubated with the previously characterized SPIONs at a concentration of 100 µg·mL^-1^ Fe_3−δ_O_4_ for 24 h to generate SPION-associated mEVs (**Figure S3**). Following SPION exposure, the cells were further cultured for 48 h, after which the extracellular vesicles were collected and purified by differential centrifugation, filtration, and ultracentrifugation. The resulting mEVs were characterized by NTA to determine their particle concentration and size distribution, as shown in the Supporting Information (**Figure S4**). In parallel, PEGylated liposomes composed of DPPC, cholesterol, and DSPE-PEG2000 at a molar ratio of 85:10:5 were prepared in the presence of labelled siRNA and characterized by NTA. Based on the NTA measurements, equivalent numbers of mEVs and PEGylated liposomes were combined to ensure a comparable particle ratio between the two populations. The two nanovesicle populations were subsequently subjected to repeated freeze-thaw cycles to promote membrane contact and lipid mixing^72,73^, resulting in the formation of magnetic extracellular vesicle-liposome hybrids.

**Scheme 3:**
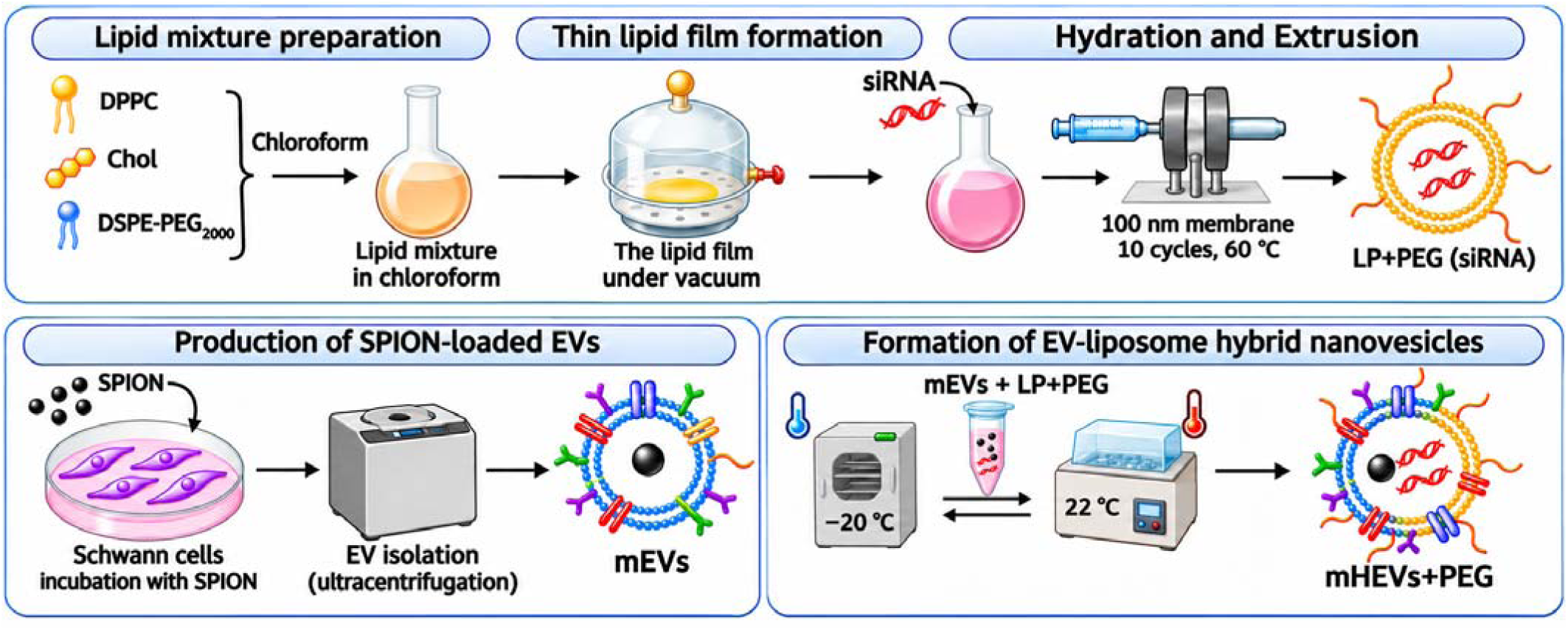
Schematic illustration of the preparation of EVs–liposome hybrids.

### 3.2. Evaluation of extracellular vesicles-liposome membrane fusion

Membrane interaction between liposomes and SPION-loaded EVs was first evaluated using a FRET-based lipid-mixing assay (**Figure 1a**). NBD-PA and Rhod-PE were incorporated into the liposomal membrane as a fluorescent donor-acceptor pair. Upon dilution of these fluorescent lipids into an unlabelled membrane, the distance between the fluorescent molecules increases, resulting in decreased FRET and increased NBD fluorescence^74,75^. The NBD fluorescence increase was approximately 5 ± 1% for liposomes alone and 9 ± 2% for PEGylated liposomes. When the fluorescent liposomes were combined with mEVs, the corresponding signal increased to approximately 14 ± 2% for mHEVs and 33 ± 1% for mHEVs+PEG (**Figure 1b**). These results indicate greater lipid mixing when PEGylated liposomes were used. The higher NBD signal observed for mHEVs+PEG is therefore consistent with enhanced interaction and lipid mixing between the liposomal and extracellular vesicles membranes. PEG may modify membrane hydration, steric interactions, and the effective distance between interacting membranes, thereby influencing membrane association and mixing ^43,74^. The increase in fluorescence should, however, not be interpreted as direct quantitative proof of complete fusion of all vesicles. FRET-based assays primarily provide evidence of lipid mixing, which may result from partial membrane fusion or other forms of membrane interaction^74,75^. The FRET results were complemented by flow-cytometry analysis.

**Figure 1.**
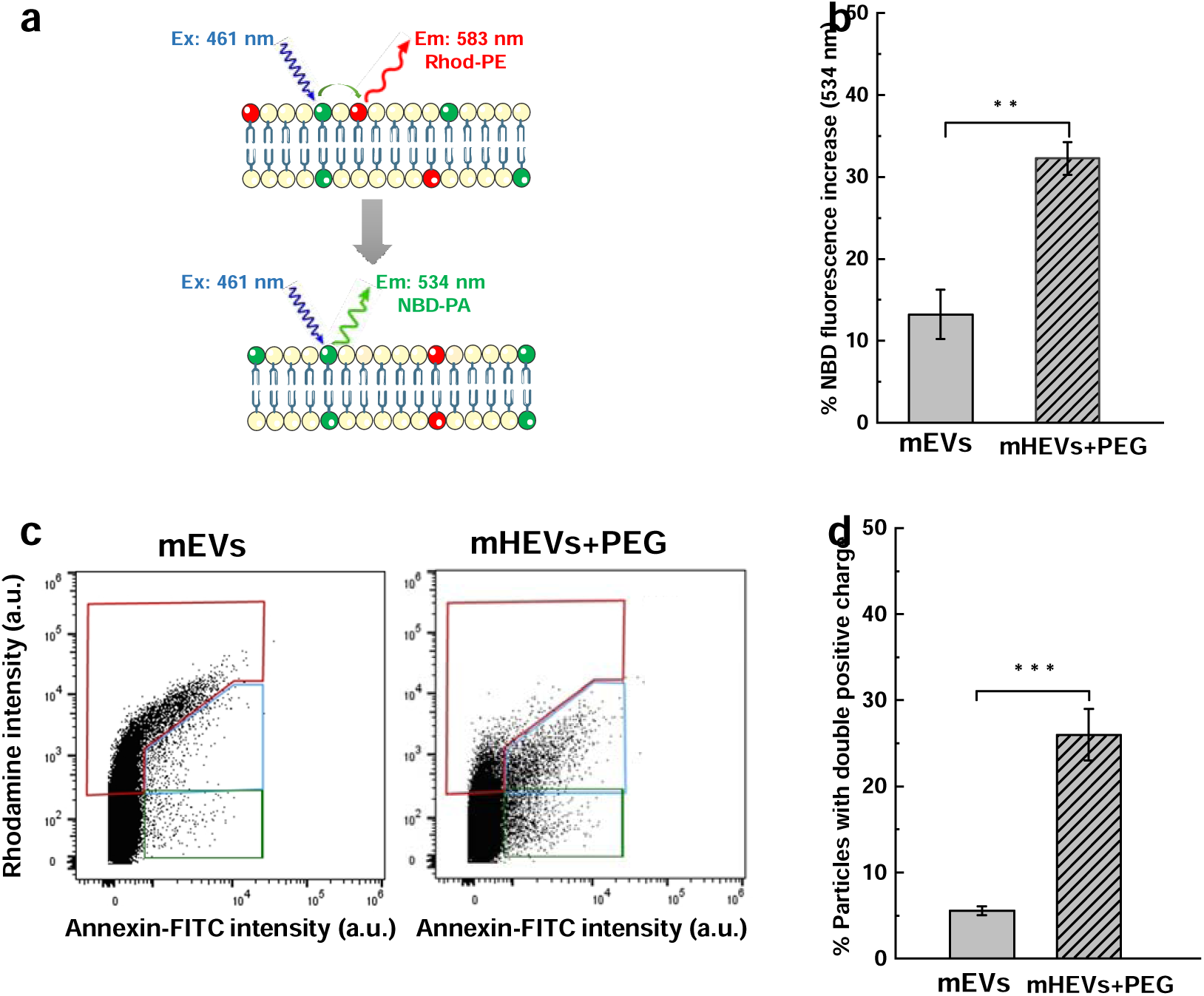
(a) Schematic representation of the FRET-based lipid-mixing assay for monitoring exosome–liposome membrane fusion. (b) Percentage increase in NBD fluorescence for mHEVs and mHEVs+PEG. (c) Representative rhodamine versus Annexin V-FITC dot plots following incubation of exosomes and liposomes with or without PEG. (d) Percentage of double-positive particles detected by flow cytometry in mHEVs and mHEVs+PEG. FRET and flow cytometry provide complementary evidence of extracellular vesicles–liposome membrane fusion and hybrid nanovesicle formation. Results represent the mean ± standard deviation (n = 3, experiments performed in triplicate). ***p < 0.001.

To further investigate the interaction between the two nanovesicle populations, liposomes were labelled with Rhod-PE and EVs with Annexin V-FITC (**Figure 1c**). Single-labelled controls were used to establish the fluorescence regions for each population. Double-positive events were detected following combination of mEVs with liposomes. The proportion of double-positive events was approximately 5 ± 1% for mHEVs and increased to 25 ± 4% for mHEVs+PEG (Figure 1d). The higher proportion of double-positive events observed with PEGylated liposomes is consistent with the FRET data and supports enhanced association between the two membrane populations. The agreement between the two complementary approaches strengthens the interpretation that PEGylated liposomes undergo increased membrane interaction and lipid mixing with mEVs under the experimental conditions. Nevertheless, double-positive flow-cytometry events may represent hybrid vesicles, closely associated vesicles, or other structures containing both fluorescent signals. Consequently, these results are interpreted as evidence of enhanced extracellular vesicles-liposome association and membrane mixing rather than as definitive evidence of complete membrane fusion.

Taken together, the FRET and flow-cytometry results support the formation of a hybrid nanovesicle population following the freeze-thaw procedure, with PEGylation increasing the extent of membrane interaction detected under the tested conditions.

### 3.4. Physicochemical characterization of the hybrids

The physicochemical properties of the different nanovesicle formulations are summarized in Table S1 (Figure 2a and 2b). Liposomes displayed an average hydrodynamic diameter of 124 ± 6 nm, a zeta potential of −41 ± 3 mV, and a PDI of 0.673. PEGylated liposomes displayed a similar diameter of 121 ± 5 nm, while their surface potential was less negative (−19 ± 4 mV), with a PDI of 0.264. The mEVs displayed an average hydrodynamic diameter of 120 ± 8 nm, a zeta potential of −12 ± 4 mV, and a PDI of 0.825. Following hybridization, the hydrodynamic diameter increased to 146 ± 4 nm for mHEVs and to 158 ± 8 nm for mHEVs+PEG. The corresponding zeta potentials were −11 ± 5 mV and −10 ± 4 mV, respectively. The PDI of mHEVs+PEG was 0.334.

**Figure 2.**
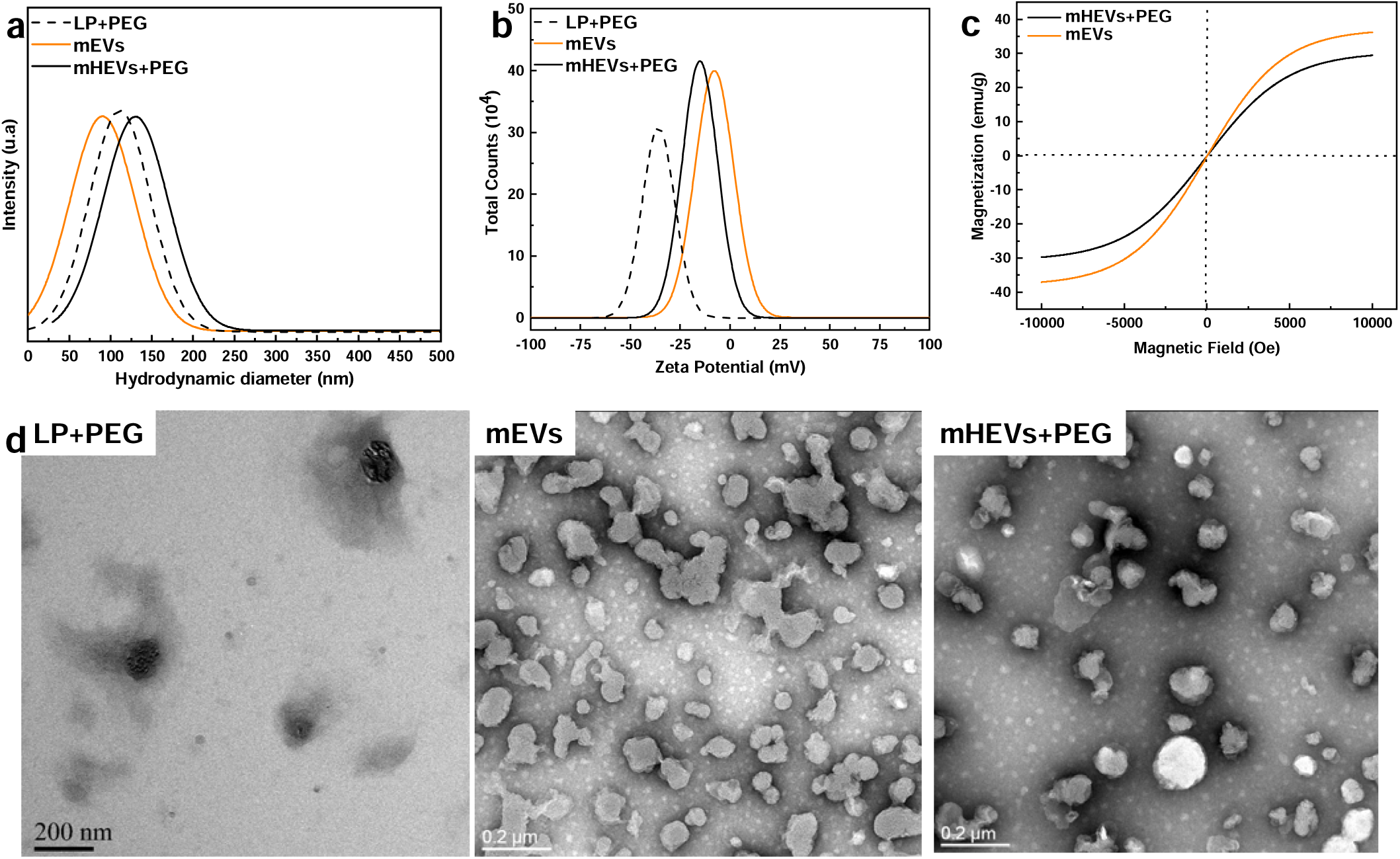
Characterization of nanovesicles. TEM micrographs of LP+PEG (A), mEVs (B) and mHEVs+PEG (C). Magnetization curves of mEVs and mHEVs+PEG in DMEM at 300 K.

The increase in hydrodynamic diameter following hybridization is compatible with the formation of larger structures resulting from the interaction of extracellular vesicles and liposomal membranes (Figure 2a). The relatively less negative surface potential of PEGylated liposomes compared with non-PEGylated liposomes is consistent with the presence of a hydrophilic PEG layer at the membrane surface. PEGylation can alter the interfacial properties of lipid nanoparticles and reduce the magnitude of surface-charge measurements^76,77^. The lower PDI measured for mHEVs+PEG compared with mEVs indicates a narrower apparent size distribution under the conditions used for DLS measurements. However, DLS measurements of extracellular-vesicle and hybrid-vesicle preparations should be interpreted with caution because heterogeneous populations may contribute to the measured intensity-weighted distribution^78^. The magnetic properties of Fe_3−δ_O_4_ nanoparticles, mEVs, and mHEVs+PEG were investigated by vibrating sample magnetometry (Figure S1 and 2c). The Fe_3−δ_O_4_ nanoparticles exhibited a saturation magnetization of approximately 60 emu.g^-1^ of iron oxide (Figure S1). Incorporation of the magnetic material into extracellular vesicles resulted in a lower mass-normalized magnetization, with values of approximately 25 emu.g for mEVs and 19 emu.g^-1^ for mHEVs+PEG.

The decrease in magnetization after incorporation into vesicular structures is expected because the measured mass includes not only magnetic iron oxide but also the diamagnetic biological and lipid components of the nanovesicles. Similar considerations apply to other nanoparticle-containing hybrid nanostructures^79^. The remanent magnetization and coercive field were close to zero, consistent with predominantly superparamagnetic behavior at room temperature. Such behavior is advantageous for nanoscale magnetic systems because the particles can respond to an external magnetic field while minimizing persistent magnetization after removal of the field. The magnetic measurements therefore demonstrate that the incorporation of SPIONs into the hybrids provides a measurable magnetic property while preserving the nanoscale vesicular structure.

TEM analysis further confirmed the nanoscale morphology of the formulations (Figure 1d). PEGylated liposomes displayed an average diameter of approximately 99 ± 9 nm, while mEVs displayed a diameter of approximately 115 ± 7 nm. mHEVs+PEG displayed a diameter of approximately 120 ± 10 nm by TEM. The smaller dimensions measured by TEM compared with DLS are expected because TEM evaluates dried particles, whereas DLS measures the hydrodynamic diameter of hydrated structures. The spherical morphology observed by TEM was consistent with the expected morphology of lipid vesicles and extracellular vesicles.

### 3.6. Storage stability of mHEVs+PEG

The stability of mHEVs+PEG was evaluated during storage at 4°C by monitoring hydrodynamic size over time (Figure S5). The hybrids maintained a relatively stable hydrodynamic diameter, remaining close to approximately 118 ± 7 nm during the observation period. The maintenance of nanoscale size without a pronounced increase in hydrodynamic diameter suggests that the hybrid preparation did not undergo extensive aggregation under the tested storage conditions. The presence of PEG may contribute to colloidal stability by providing steric stabilization of the vesicular surface^80^. These observations indicate that mHEVs+PEG can maintain relatively stable colloidal properties during storage at 4°C over the experimental period investigated.

### 3.7. Stability in protein-containing media

Because nanocarriers intended for biological applications are exposed to proteins and other biomolecules in biological fluids, the behavior of mHEVs+PEG was investigated in DMEM containing 0, 10, and 50% FBS (Figure 3). After 72 h, the measured hydrodynamic diameters were 181 ± 10 nm, 178 ± 8 nm, and 145 ± 11 nm in 0, 10, and 50% FBS, respectively. The corresponding zeta potentials were −10 ± 3, −11 ± 4, and −12 ± 5 mV. No major alteration in surface charge was observed between the different serum conditions. Although serum exposure can lead to adsorption of proteins onto nanoparticle surfaces and changes in their apparent physicochemical properties^81^, the relatively similar zeta-potential values observed here indicate that the surface charge of mHEVs+PEG remained within a comparable range under the tested conditions.

**Figure 3.**
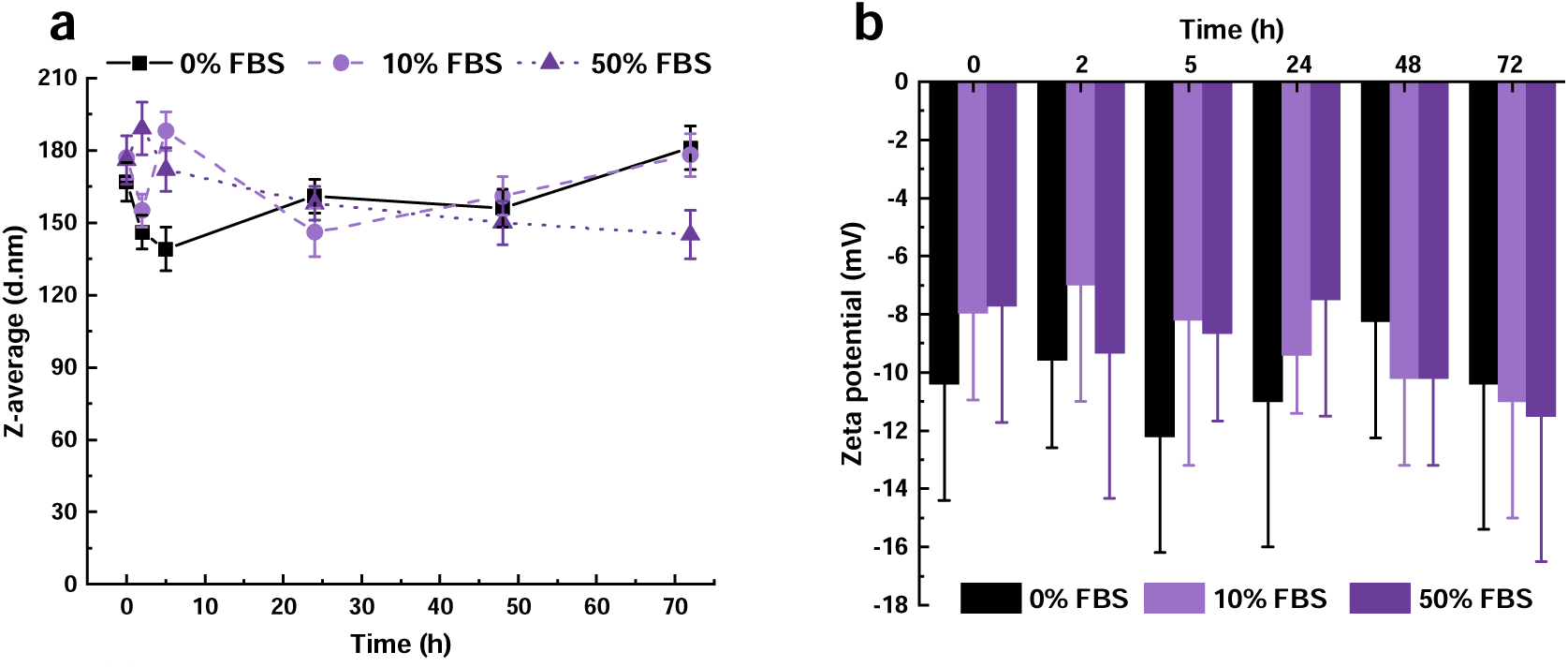
(a) The mean hydrodynamic diameter of the mHEVs+PEG after contact with different % of serum. (b) The Zeta potential of the mHEVs+PEG after contact with different % of serum. Results represent the mean ± standard deviation (n = 3, experiments performed in triplicate).

The observed differences in hydrodynamic diameter did not indicate a progressive increase in size with increasing serum concentration. These findings are compatible with a relatively stable colloidal behavior in protein-containing media. The presence of PEG may contribute to this behavior through steric shielding and modification of nonspecific interactions with proteins^81^. However, size and zeta-potential measurements alone cannot establish the composition of a protein corona or demonstrate complete resistance to protein adsorption. Additional proteomic or biochemical analyses would be required to characterize the molecular composition of proteins associated with the hybrids^81^.

### 3.5 Cytocompatibility and apoptosis analysis of the hybrids

The effect of mHEVs+PEG on the metabolic activity of MSC-80 cells was evaluated using an MTT assay (Figure 4). At 37 °C, no significant difference in metabolic activity was observed between control cells and cells treated with mHEVs+PEG, regardless of the incubation time. Overall, the MTT signal remained close to that of the control, with values ranging approximately from 90% to 100%. These results indicate that exposure to the hybrids did not result in a detectable decrease in the metabolic activity of MSC-80 cells under the experimental conditions investigated.

**Figure 4.**
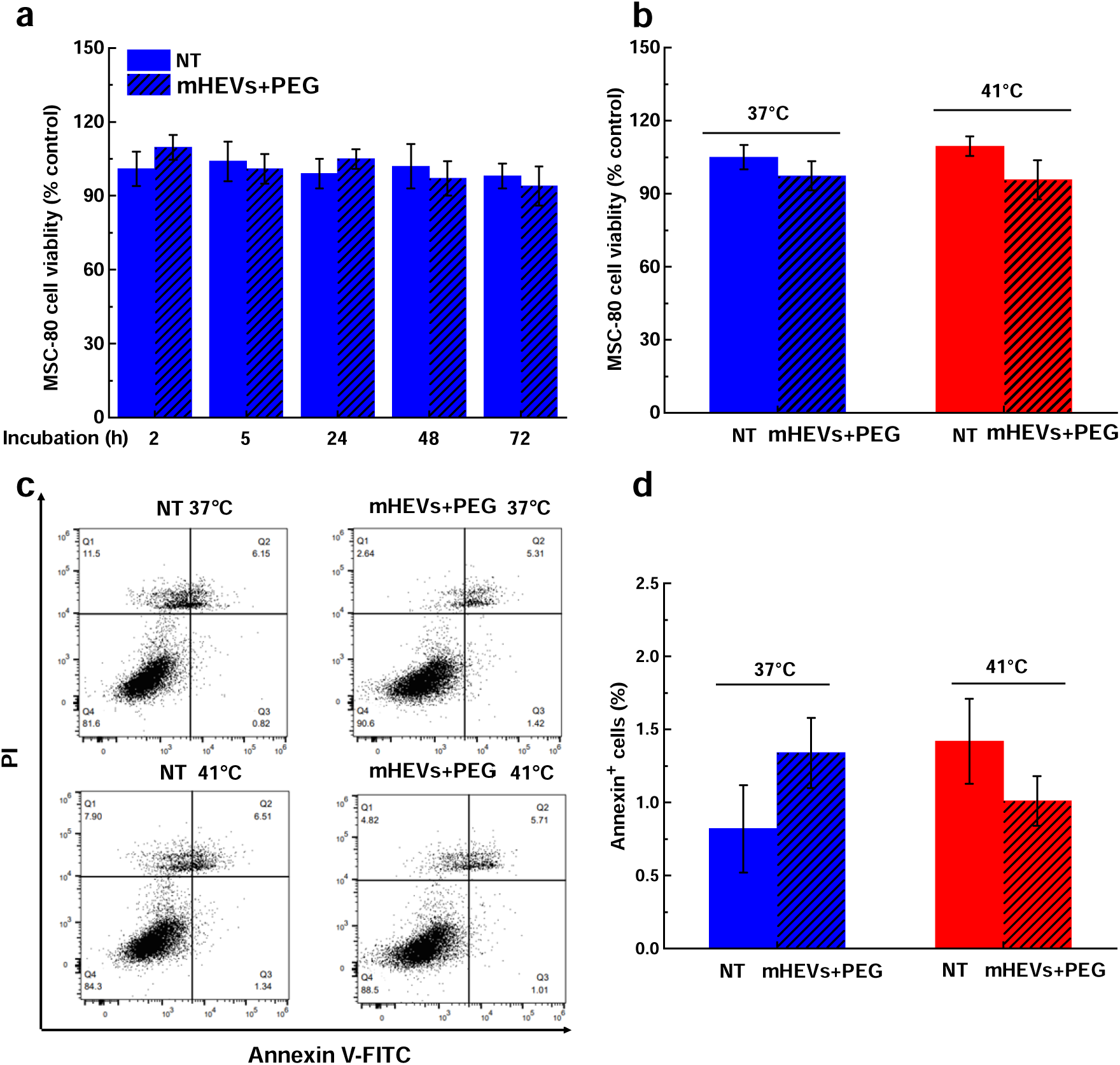
Metabolic activity and apoptosis of MSC-80 cells following mHEVs+PEG treatment. (a) Metabolic activity after 2–72 h of treatment at 37 °C. (b) Metabolic activity after 24 h at 37 °C or 5 h at 41 °C followed by 19 h at 37 °C. (c) Representative Annexin V-FITC/PI flow cytometry plots of control (NT) and mHEVs+PEG-treated cells under the conditions described in (b). (d) Quantification of early apoptotic cells (Annexin V^+^/PI^-^, Q3). Data are presented as mean ± SD (n = 3 independent experiments). NT: non-transfected cells.

To further assess the effect of elevated temperature, a second experiment compared cells maintained at 37 °C with cells exposed to 41 °C for 5 h, followed by incubation at 37 °C. No significant difference in MTT signal was observed between the different conditions. The maintenance of metabolic activity within a range close to 90–100% indicates that neither treatment with mHEVs+PEG nor transient exposure to 41 °C resulted in a detectable loss of cellular metabolic activity. These results indicate that mHEVs+PEG showed good compatibility with MSC-80 cells under the experimental conditions investigated, with no detectable effect of incubation time or temperature on cellular metabolic activity.

To complement the MTT assay, apoptosis was evaluated using Annexin V/PI staining (Figure 4c-4d). Early apoptotic cells represented a low proportion of the population under the tested conditions. The reported early-apoptosis values remained within approximately the 1% range, with no clear increase associated with exposure to mHEVs+PEG or to 41°C. These results are consistent with the MTT data and indicate that the magnetic hybrids did not induce a detectable increase in early apoptosis under the experimental conditions used. The combination of MTT and Annexin V/PI analyses therefore supports the cytocompatibility of the mHEVs+PEG formulation in MSC-80 cells under the conditions investigated. Nevertheless, longer exposure periods and additional assays of cellular stress would be required for a comprehensive assessment of biocompatibility.

### 3.10. Cellular uptake of LP+PEG and mHEVs+PEG nanovesicles

The interaction of the different nanovesicle formulations with MSC-80 cells was investigated by confocal microscopy (Figure 5). Colocalization of nanoparticles with cells were detected following incubation with both LP+PEG and mHEVs+PEG. Quantification of fluorescence revealed an average signal of approximately 33.6 ± 7% for LP+PEG and 60.1 ± 4% for mHEVs+PEG under the tested conditions. The higher fluorescence associated with cells treated with mHEVs+PEG indicates greater cellular association of fluorescent nanovesicle-derived material.

**Figure 5.**
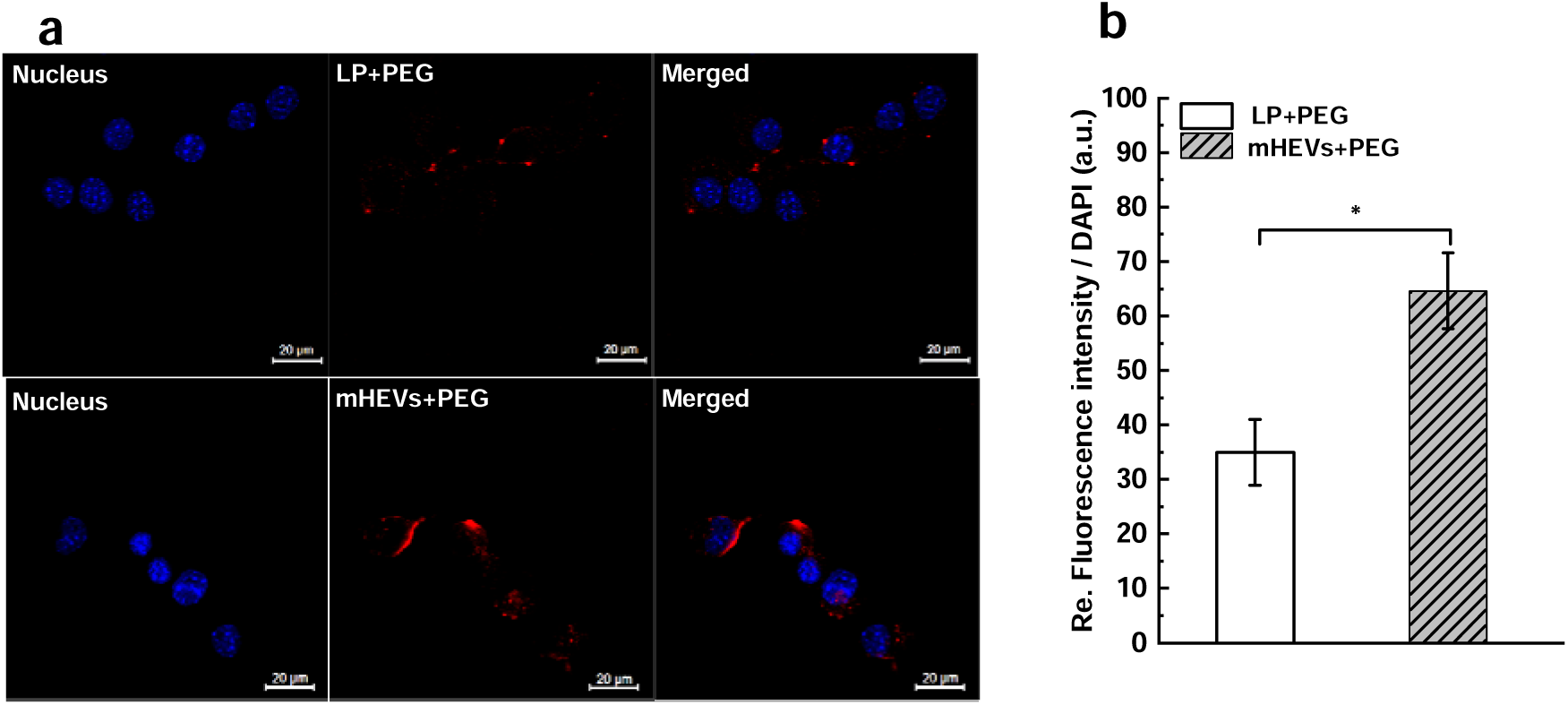
(a) Confocal microscopy images of MSC-80 cells growing in a medium containing mHEVs+PEG and LP+PEG for 24 h. (b) The fluorescence intensity of LP+PEG and mHEVs+PEG. * P < 0.05;

This observation is consistent with the possibility that the biological membrane of the extracellular vesicles component modifies interactions with Schwann cells. Extracellular vesicles can interact with recipient cells through several mechanisms, including receptor-mediated association, endocytosis, and membrane-related processes^82,83^. However, the present fluorescence measurements do not distinguish between surface-associated material and internalized nanovesicles. The increased fluorescence should therefore be described as higher cell-associated fluorescence rather than definitive evidence of more efficient intracellular uptake. Additional quantitative uptake assays, intracellular trafficking studies, and membrane-impermeable quenching controls would be required to distinguish surface association from internalization.

### 3.11. Cellular delivery and detection of model siRNA and magnetic components of hybrids

The labeled siRNA was incorporated into the liposomal component to enable direct visualization of the model cargo. Following hybridization with mEVs, fluorescence originating from the model siRNA was detected in association with the hybrids and with MSC-80 cells (Figure 6a). The presence of model-siRNA-associated fluorescence after hybridization demonstrates the feasibility of following the model nucleic acid during the preparation and cellular-exposure steps. This provides an important proof of concept because the objective of the present study was to establish a hybrid carrier capable of associating with a model siRNA rather than to demonstrate functional gene silencing.

**Figure 6.**
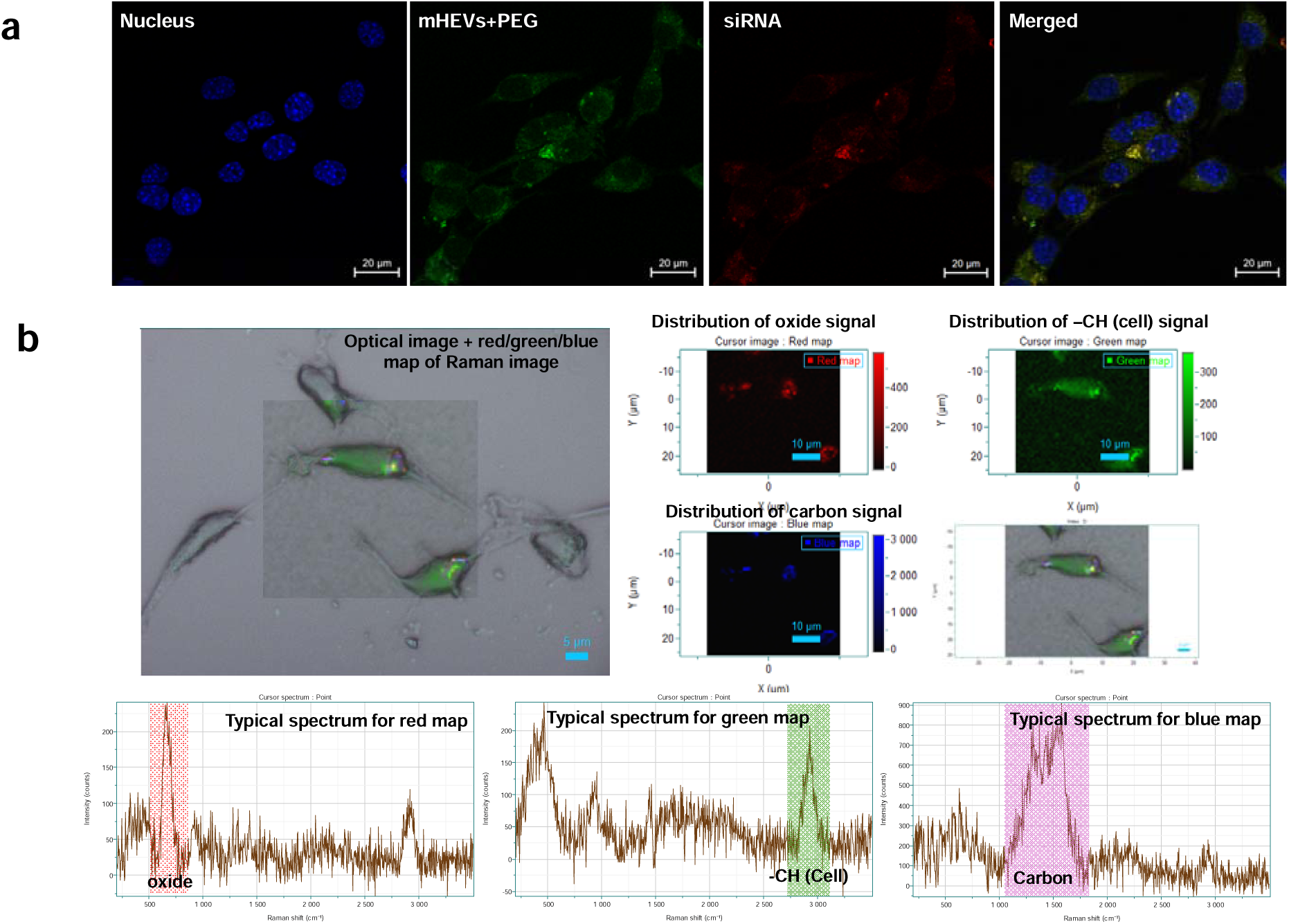
Confocal microscopy and Raman imaging of MSC-80 cells following 24 h incubation with mHEVs+PEG. (a) Confocal images showing fluorescence associated with mHEVs+PEG loaded with fluorescent model siRNA (3 nmol). (b) Raman spectral imaging showing the distribution of SPION-associated material within the cellular area.

Confocal microscopy further showed fluorescent signals associated with cells following exposure to mHEVs+PEG. These observations are consistent with cellular association and/or uptake of model-siRNA-containing hybrids. However, fluorescence microscopy alone cannot establish whether the model siRNA was released from the hybrids, escaped from endosomal compartments, or remained associated with vesicular membranes. Similarly, the present study does not establish the intracellular stability or functional activity of the model siRNA. Thus, the fluorescence data demonstrate the feasibility of tracking a model siRNA within the hybrid delivery platform, while additional experiments are required to establish intracellular release and functional delivery.

Raman spectroscopy was used to investigate the cellular association of the magnetic component of the hybrids (Figure 6b). Raman spectra obtained from cells treated with mHEVs+PEG displayed signals in the low-wavenumber region characteristic of iron oxide-containing material. Spatial Raman mapping revealed localized signals distributed within the cellular area. The presence of iron oxide-associated Raman features provides complementary evidence that SPION-containing material was associated with MSC-80 cells following exposure to mHEVs+PEG. These observations are consistent with the confocal microscopy results and indicate that the magnetic component of the hybrids can be detected after cellular exposure. Nevertheless, Raman detection of iron oxide does not demonstrate that the SPIONs remained incorporated within intact hybrids after interaction with cells. The data should therefore be interpreted as evidence of cellular association of SPION-containing material rather than definitive proof of intact hybrid-vesicle internalization. Together, fluorescence and Raman analyses support the feasibility of internalising the magnetic hybrids and their model siRNA cargo with Schwann cells.

### 3.7 Hsp70 Protein Quantification

Protein misfolding and the accumulation of abnormal protein aggregates can contribute to cellular dysfunction in Schwann cells. Heat shock proteins (HSPs), particularly Hsp70, are molecular chaperones that play an important role in maintaining protein homeostasis by assisting the folding and handling of misfolded proteins and contributing to their clearance through cellular degradation pathways, including the ubiquitin–proteasome system and chaperone-mediated autophagy^84,85^. Therefore, Hsp70 represents an important component of the cellular response to protein stress and may contribute to limiting the accumulation of potentially toxic protein species in Schwann cells.

In the present study, we investigated Hsp70 expression to characterize the cellular response to the thermal condition used in our experiments and to determine whether the presence of mHEVs+PEG modified this response. Cells were exposed to 41°C by directly increasing the temperature of the cell-culture incubator. Importantly, no alternating magnetic field or magnetic heating^86^ was applied in these experiments; therefore, the increase in temperature was generated solely by the incubator. Hsp70 expression was evaluated at both the mRNA and protein levels using RT-qPCR and Western blotting, respectively, while immunocytochemistry was performed to examine its cellular distribution.

#### Expression of Hspa1a mRNA in MSC-80 cells

The expression of *Hspa1a*, the gene encoding Hsp70, was analyzed by RT-qPCR using specific primers. As shown in Figure 7a, *Hspa1a* was expressed under all experimental conditions, although its relative expression varied according to the temperature condition. At 37°C for 24 h, *Hspa1a* expression was similar in cells treated with or without mHEVs+PEG. In contrast, exposure to 41°C for 5 h resulted in a marked increase in *Hspa1a* expression in MSC-80 cells, both in the presence and absence of mHEVs+PEG. These results indicate that the 41°C condition was associated with activation of the heat-shock response, whereas the presence of mHEVs+PEG did not produce an additional detectable effect under the conditions tested.

**Figure 7.**
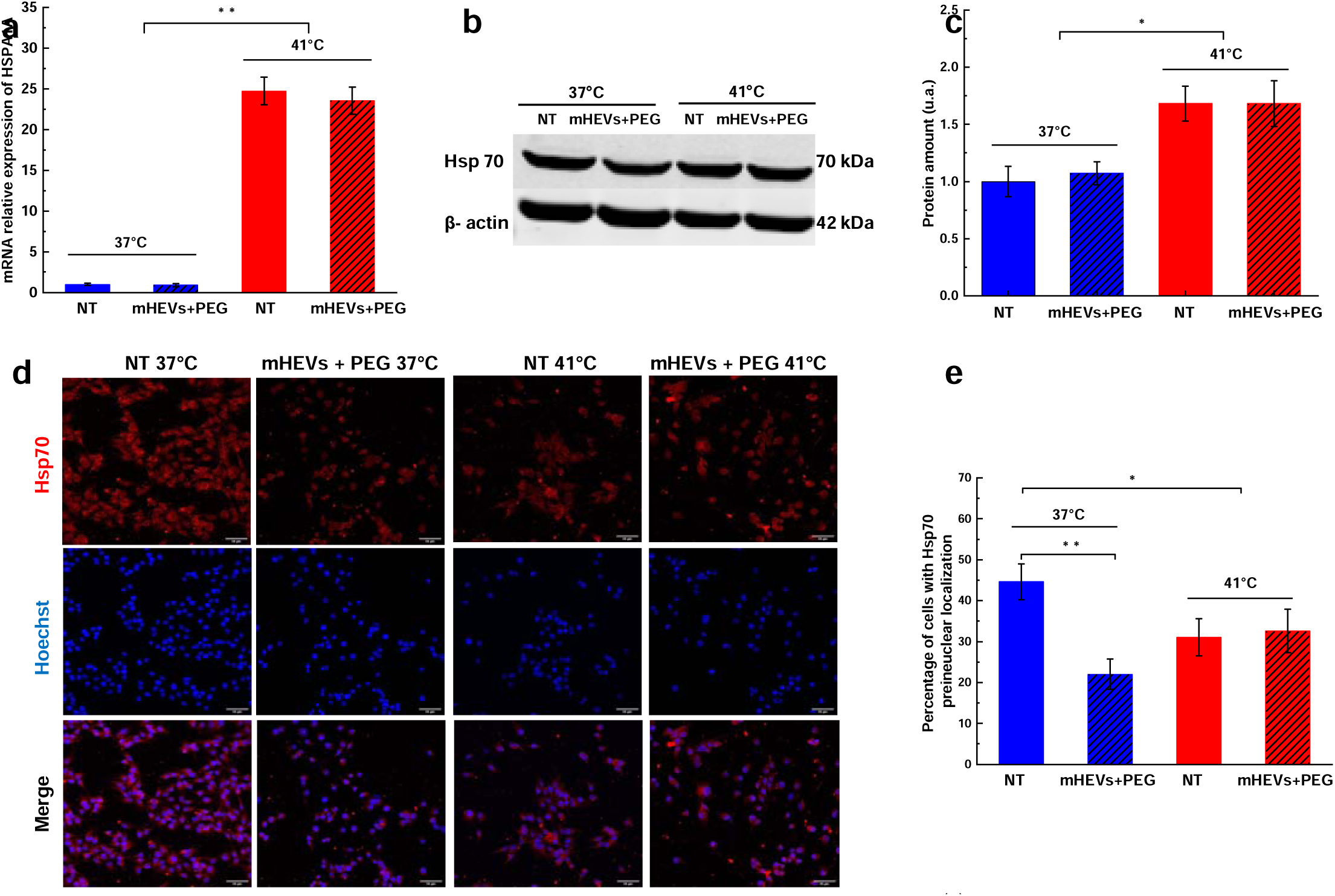
Hsp70 expression in MSC-80 cells following thermal stress. (a) Relative Hspa1a mRNA expression assessed by RT-qPCR. (b) Representative Western blot of Hsp70. (c) Relative Hsp70 protein quantification. (d) Representative immunocytochemistry images showing Hsp70 expression (red) and Hoechst-stained nuclei (blue). Cells were maintained at 37 °C or exposed to 41 °C for 5 h, with or without mHEVs+PEG. Quantitative data are expressed relative to the 37 °C control and presented as mean ± SD from at least three independent experiments. Statistical significance was assessed using the Mann–Whitney U test (p < 0.05; p < 0.01). Scale bar: 10 µm. NT: non-transfected cells.

#### Hsp70 protein expression in MSC-80 cells

Hsp70 protein expression was subsequently evaluated by Western blotting (Figure 7b and 7c). The strongest Hsp70 signal was observed in cells exposed to 41°C for 5 h, compared with cells maintained at 37°C. This observation is consistent with the activation of the heat-shock response following exposure to elevated temperature. No additional increase in Hsp70 protein expression was observed that could be specifically attributed to the presence of mHEVs+PEG under the conditions tested. These results suggest that the observed increase in Hsp70 expression was primarily associated with the thermal stimulus.

The difference between the changes observed at the mRNA and protein levels should be interpreted with caution, as transcriptional and translational responses occur on different timescales. Therefore, the present data do not allow the difference between the mRNA and protein responses to be specifically attributed to the half-life of Hsp70.

#### Hsp70 expression in MSC-80 cells

Hsp70 expression was further investigated by immunocytochemistry using a specific anti-Hsp70 antibody and confocal microscopy (Figure 7d and 7e). The nuclei were stained blue with Hoechst, whereas Hsp70 was detected in red. Hsp70 was detected in cells under both temperature conditions. Following exposure to 41°C, an increase in Hsp70-associated fluorescence was observed compared with cells maintained at 37°C. This observation is consistent with the activation of the cellular heat-shock response under the elevated-temperature condition.

However, the immunocytochemical analysis provides information on Hsp70 expression and intracellular distribution but does not establish a direct relationship between Hsp70 localization and PMP22 aggregation or protein clearance.

Overall, the RT-qPCR, Western blotting, and immunocytochemistry results indicate that exposure to 41°C induces a cellular heat-shock response characterized by increased Hsp70 expression. In contrast, the presence of mHEVs+PEG did not result in an additional detectable Hsp70 response under the experimental conditions used. These findings demonstrate the cellular response to the applied thermal condition but do not establish a magnetic hyperthermia effect, as the experiments were performed by direct temperature exposure rather than by heating the SPIONs with an alternating magnetic field.

## 4 Conclusion

In this study, magnetic extracellular vesicle–liposome hybrids were developed by combining SPION-loaded Schwann cell-derived EVs with siRNA-loaded PEGylated liposomes through repeated freeze–thaw cycles. FRET and flow cytometry analyses supported membrane mixing and vesicle association, while physicochemical characterization confirmed the nanoscale size, colloidal stability, and magnetic properties of the resulting hybrids. The mHEVs+PEG formulation exhibited enhanced cell-associated fluorescence compared with PEGylated liposomes, without detectable cytotoxic or pro-apoptotic effects under the tested conditions. Furthermore, exposure to 41 °C induced an Hsp70 response independently of hybrid treatment. Overall, this study establishes a proof of concept for magnetic EV–liposome hybrids as a multifunctional nanocarrier platform with potential applications in peripheral nervous system disorders. By integrating the biological properties of Schwann cell-derived EVs, siRNA-loading capacity, and magnetic functionality, this approach opens new perspectives for developing nanomedicine strategies targeting peripheral neuropathies.

## Acknowledgements

The authors thank the IVeTh platform for access to instrumentation, Amanda Silva and F. Gazeau for fruitful discussions on extracellular vesicles, and Charbel Massaad and Liliane Massaad for discussions on Charcot–Marie–Tooth disease. The authors also acknowledge the BioMedTech facilities, INSERM US36, CNRS UAR2009, Université Paris Cité, for providing access to instrumentation for molecular and cellular biology experiments (Western blotting, RT-qPCR, and cell sorting). The schematic illustrations of the experimental protocols and the graphical abstract were created using the free version of BioRender. AI tools were used solely to improve the visual quality of schematic illustrations.

