## SUPPORTING INFORMATION for "PEGylated Extracellular Vesicle–Liposome Hybrids for siRNA Delivery and Enhanced Cellular Uptake in Schwann Cells"

Email: [zied.ferjaoui@ u-pariscite.fr](mailto:zied.ferjaoui@%20u-pariscite.fr%20)

Email: [Sophie.bernard@u-pariscite.fr](mailto:Sophie.bernard@u-pariscite.fr)

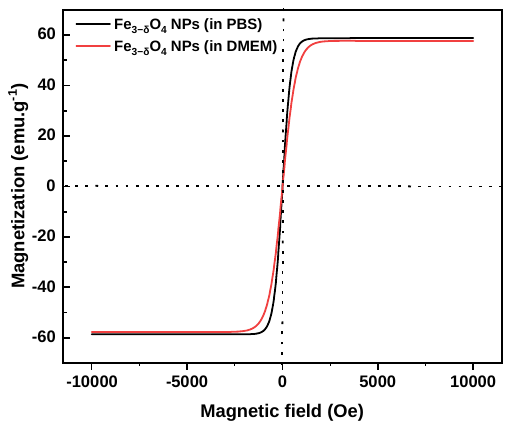

**Figure S1.** Magnetization curve of Fe_3-δ_O_4_ NPs in PBS and DMEM at 300 K.

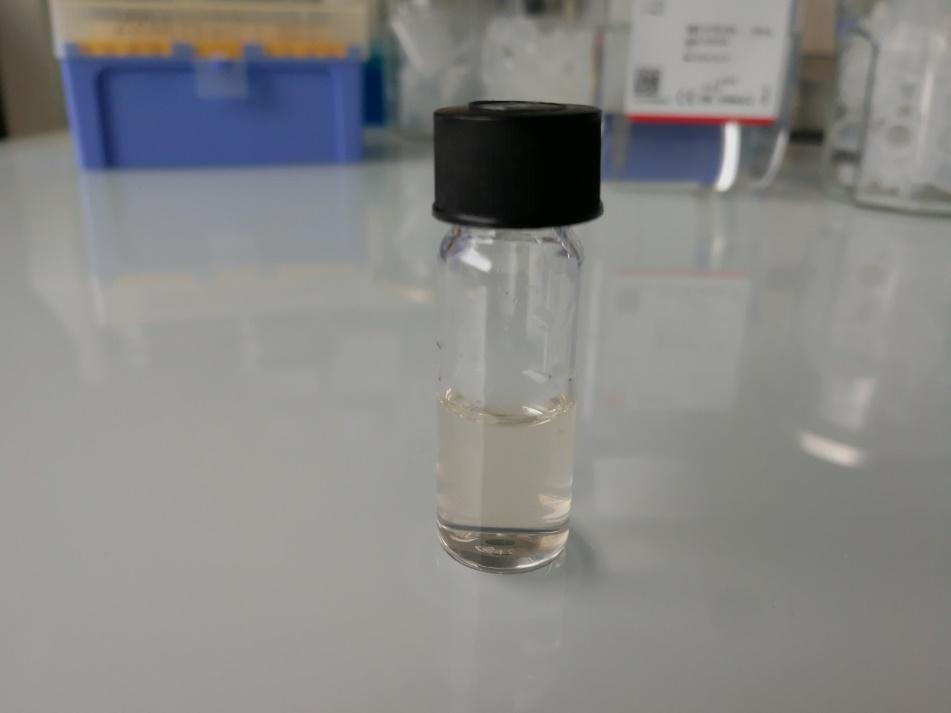

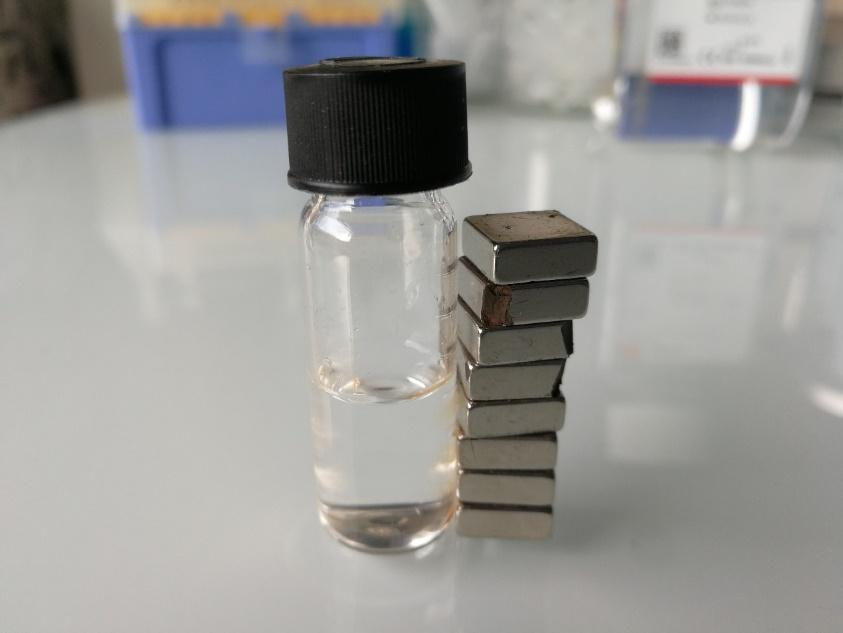

**B**

**A**

**Figure S2.** Magnetic separations of mHEVs+PEG dispersed in PBS (A) without a magnet and (B) in contact with it.

**Quantification of iron oxide nanoparticles in mHEVs**

We incubated the MSC-80 cells in a medium that contains 100 µg.mL^-1^ of SPIONs. To purify the EVs, we perform a series of ultracentrifugation steps. Then, we lyzed mHEVs+PEG to release the encapsulated Fe_3-δ_O_4_ NPs by adding Tween 20. The SPIONs were analyzed to determine the concentration, using UV-Vis spectroscopy. The absorbance of iron oxide nanoparticles was measured at a wavelength of 360 nm. We first set a series of standard concentrations for the iron oxide nanoparticles, as shown in Figure S1.

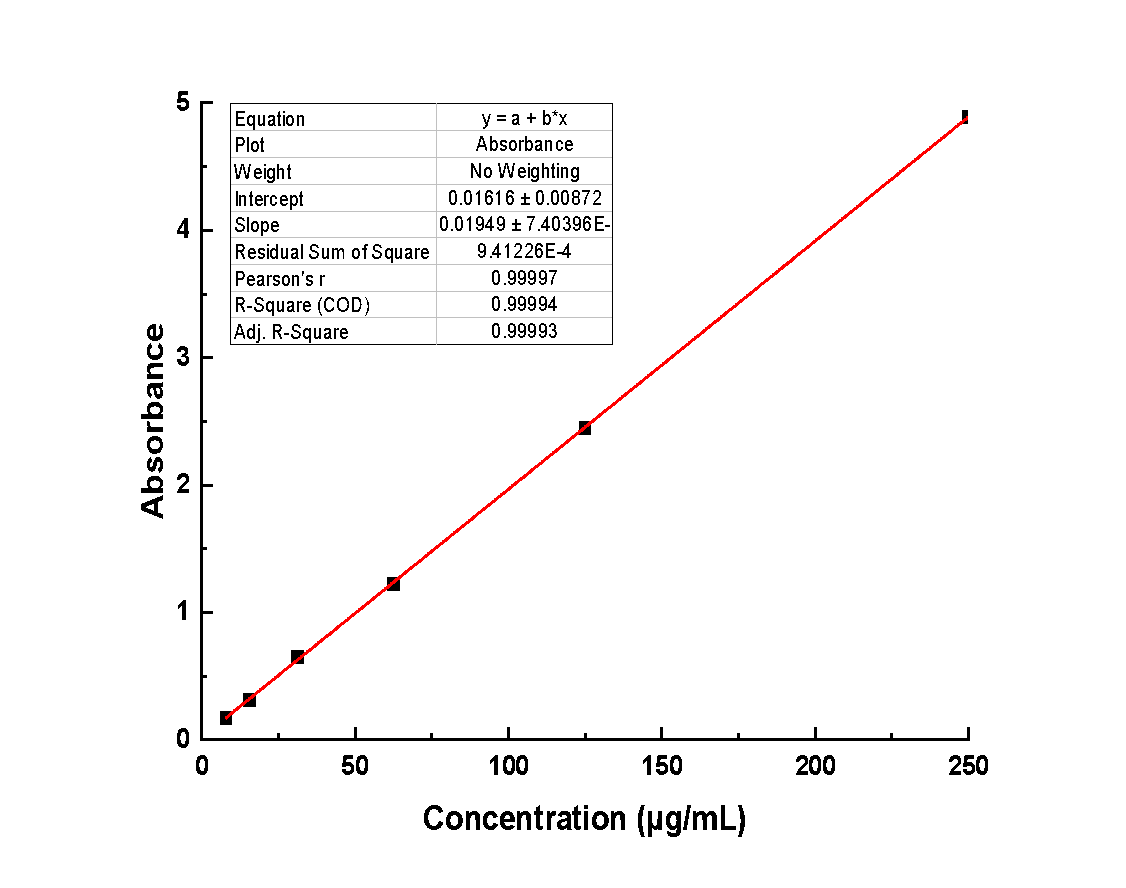

**Figure S3.** Fitting curve for the corresponding absorbance to specific concentration of Fe_3-δ_O_4_ NPs (wavelength: 360 nm).

We tested the mean absorbance value of our sample as 1.8, thus we then know the concentration of the iron oxide nanoparticles in it as to be around 91.5 μg.mL^-1^.

**Table S1.** Particle size and zeta potential of nanovesicles.

|  | LP | LP+PEG | mEVs | mHEVs | mHEVs+PEG |
| --- | --- | --- | --- | --- | --- |
| Mean diameter (nm) | 124 ± 6 | 121 ± 5 | 120 ± 8 | 146 ± 4 | 158 ± 8 |
| Zeta potential (mV) | -41 ± 3 | -19 ± 4 | -12 ± 4 | -11 ± 5 | -10 ± 4 |
| PDI | 0.673 | 0.264 | 0.825 | 0.669 | 0.334 |

| 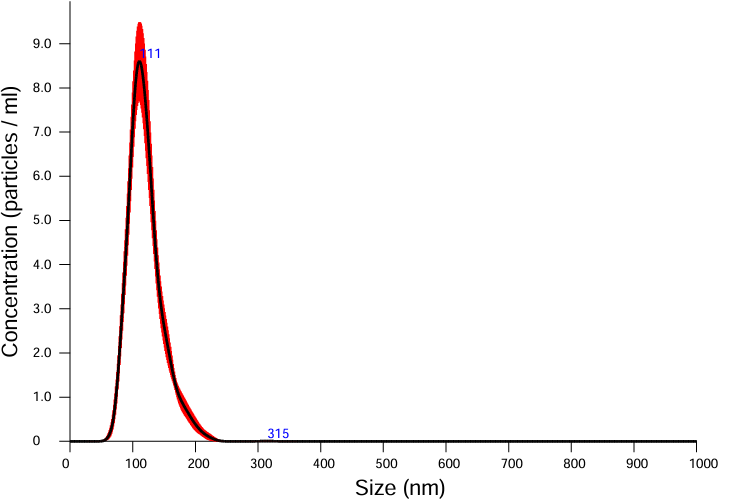  **a** | 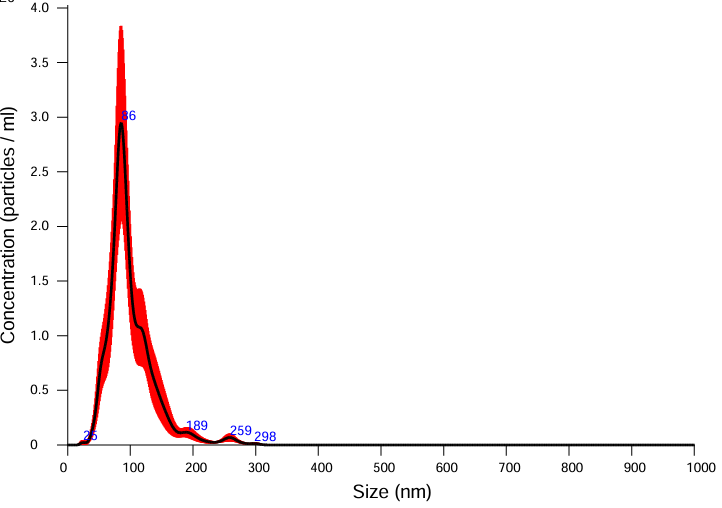  **b** |
| --- | --- |

**Figure S4.** Particle size and concentration determined by NTA for (a) LP+PEG and (b) mEVs.

**Stability of mHEVs+PEG in PBS**

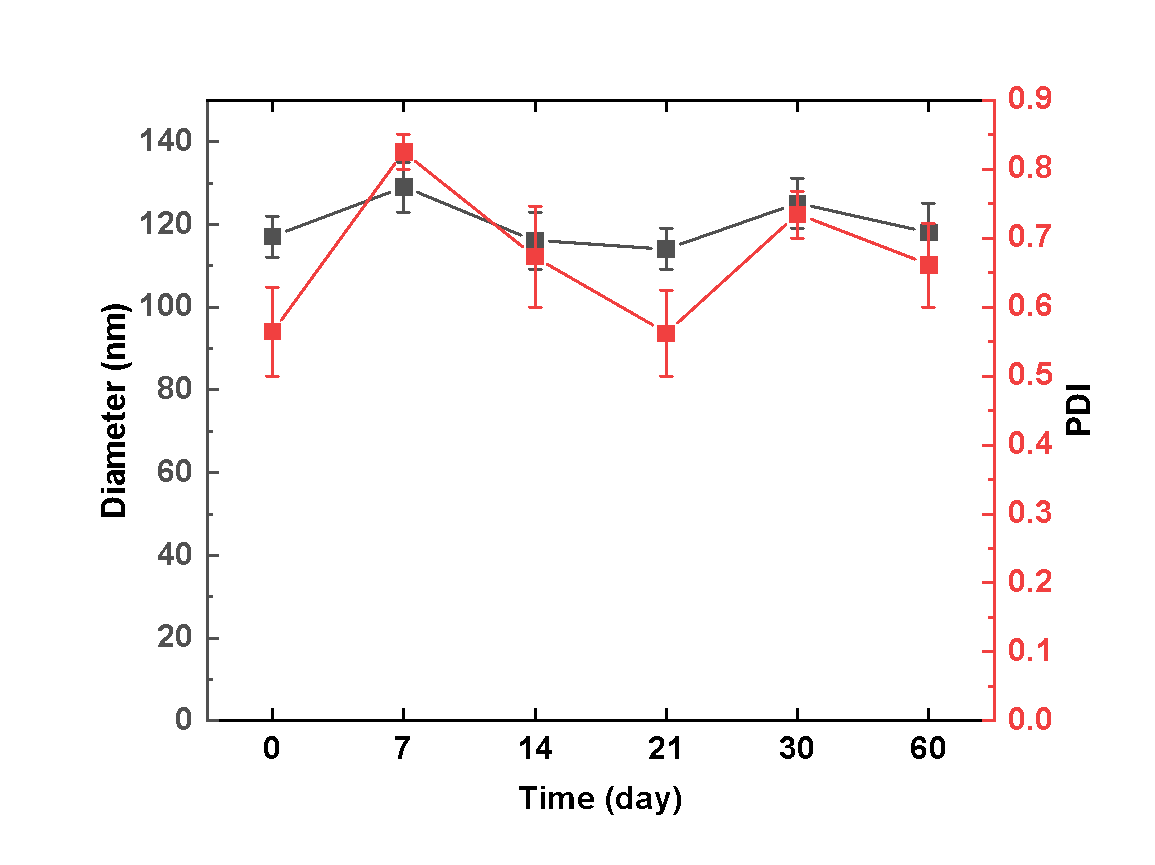

**Figure S5.** The diameters and PDI of mHEVs+PEG.
